# *SLC6A14* and brain carnitine deficiency: Could some fraction of autism be prevented?

**DOI:** 10.64898/2026.12.16.767018

**Authors:** Arthur L. Beaudet, Felix R. Jimenez-Rondan

**Affiliations:** Department of Molecular and Human Genetics, Baylor College of Medicine, Houston, TX 77030

**Keywords:** autism, blood-brain barrier, carnitine, diet, female protective effect, sex bias, *SLC6A14*, X-inactivation

## Abstract

Brain carnitine deficiency (BCD) was proposed in 2017 as a risk factor for essential autism with a strong male bias and a suggestion that some fraction of autism might be preventable. The hypothesis posits that *SLC6A14* encoded ATB^0,+^ transporter, which transports carnitine across the blood–brain barrier (BBB), escapes X-inactivation (Xi) potentially increasing carnitine delivery to the developing female brain. Expression datasets suggest that *SLC6A14* escapes Xi in some human tissues and is expressed in fetal but not adult brain. In wild-type mice, BBB transport of [^14^C]-carnitine was 1.55-fold greater in females than in males (n = 24 per sex; P < 5.9 × 10^−8^), consistent with escape from Xi. In *Slc6a14* null mice, transport was reduced 31% in hemizygous males and 62% in homozygous females, identifying *Slc6a14* as a major, sex-dependent BBB carnitine transporter. Assuming conservation between mouse and human, *SLC6A14* could escape Xi at the human BBB and be a major contributor to the female protective effect in autism, but this leaves unanswered whether carnitine supplementation can prevent some cases of autism, which is one critical test of the BCD hypothesis. This hypothesis is compelling and argues for clinical studies including testing serum carnitine in infants with autism, and trials to determine if carnitine fortification of infant diets can reduce the incidence of autism.

## Introduction

In 2017, brain carnitine deficiency (BCD) was proposed as a risk factor for essential autism with an increased male liability, driven by escape of *SLC6A14* from X-inactivation (Xi) at the blood-brain barrier (BBB), where *SLC6A14* encoded ATB^0,+^ transporter transports carnitine.^1^ Essential autism is defined here as a normal physical examination including the absence of dysmorphic features and a normal structural brain MRI similar to the definition of Miles.^2,3^ The hypothesis grew out of the discovery that deficiency of the X-linked *TMLHE* gene is a risk factor for essential autism in hemizygous males.^4^ *TMLHE* encodes trimethyllysine hydroxylase epsilon, the first enzyme in carnitine biosynthesis, suggesting that BCD may mediate this risk. The hypothesis suggests that BCD might not be restricted to *TMLHE* deficiency but might occur more broadly in essential autism and especially account for much of the high M:F ratio in essential autism. Although there is extensive evidence from in vitro and BBB cultured cell studies that the ATB^0,+^ transporter encoded by *SLC6A14* is localized in the BBB endothelium and can transport carnitine,^5-7^ there was no evidence from in vivo studies until this report. If *SLC6A14* escapes Xi, female infants could transport carnitine more effectively to the brain than male infants. The M:F ratio in essential autism (one estimate 6.5:1)^3^ is substantially higher than in profound autism (approximately 1:1). The sex ratio across the autism spectrum is critical to evaluation of the BCD hypothesis (see Discussion).

The possibility that the high M:F ratio in essential autism is partially explained by *SLC6A14* escape from Xi is consistent with the recent proposal by Talukdar & Page^8^ that the inactive X chromosome mediates the female protective effect (FPE) in autism, which is compatible with the BCD hypothesis as an autism risk factor, especially in males.

Although the BCD hypothesis report did not use the term “female protective effect,” it proposed that expression of *SLC6A14* from the inactive X accounts for much of the sex bias. The FPE might equally be called a “male liability effect” for a single FPE/MLE mechanism. The BCD hypothesis raises the compelling and potentially urgent possibility that some fraction of autism could be prevented or ameliorated by fortifying infant diets with carnitine, a possibility that remains untested.

## Material and Methods

Human tissue was obtained from two brain banks with IRB approval as described previously.^9^ Mice carrying the *Slc6a14*^tm1b(KOMP)Wtsi^ null mutation were obtained from Dr. Lauryl Nutter at the Toronto Centre for Phenogenomics as part of the Knock-out Mouse Project (KOMP) and International Mouse Phenotyping Consortium (IMPC, http://www.mousephenotype.org/). Two very similar mouse mutants are reported.^10,11^ The mouse mutations have minimal phenotypes and survive and breed well on normal chow. Wild-type and mutant mice were bred in Houston on the C57BL/6NJ background. All animals were maintained in accordance with the Guide for the Care and Use of Laboratory Animals, and applicable institutional guidelines and regulations. The facility and its program are fully AAALAC accredited. The studies were IACUC-approved.

Microarray-based DNA methylation analysis with the Infinium 450K array (Illumina, San Diego, CA, USA) was performed according to the manufacturer’s instructions and as described.^12,13^ Briefly, genomic DNA was isolated from human post-mortem brain cerebellum using the DNeasy Blood & Tissue Kit (Qiagen, Valencia, CA) and treated with RNaseA for 1 h at 45ºC. One μg of genomic DNA was used for site-specific oxidation using TrueMethyl Array Kit (Cambridge Epigenetix, Cambridge, UK). Hydroxymethylated DNA was processed using the EZ-96 DNA Methylation kit (Zymo Research Corp., Irvine, CA), and bisulfite-converted DNA was used to hybridize the Infinium Human-Methylation450 BeadChips. Hybridization signals were normalized and analyzed using the methylation module (1.9.0) available on GenomeStudio (v2011.1) software as described.^14^

L-[N-methyl-^14^C]-carnitine hydrochloride (55 mCi/mmol, 0.1uCi/ µL) was from American Radiolabeled Chemicals Inc. (St Louis, MO, USA). The indicated dose of isotope was diluted in 100 ul of saline and injected into the tail vein of 6- to 10-week-old mice. At 2 or 4 hours after injection, the mice were sacrificed under anesthesia (Isoflurane) and immediately dissected.

Each tissue was isolated and solubilized in Soluene-350 (PerkinElmer Inc.) at 60°C for 3 h and transferred into scintillation fluid (Ultima Gold, PerkinElmer) for counting.

## Results

The regulation of expression of *SLC6A14* is central to the BCD hypothesis. Human data in the GTEx Portal (https://gtexportal.org) show that *SLC6A14* is expressed most highly in the minor salivary gland, followed by lung, and is undetectable in adult brain. Expression is equivalent in male and female salivary gland (F:M 0.89) but is ∼2-fold higher in female than male lung (F:M 1.95) (Fig. S1A), suggesting that the gene escapes Xi in lung but not in salivary gland. A detailed GTEx analysis of all X-linked genes is consistent with escape in lung, colon, and small intestine, but not in pituitary, skin, and some other tissues (Fig. S1B).^15^ Escape from Xi for *SLC6A14* is likely tissue specific, as it is for many genes that escape Xi.^15^

An important question is whether *SLC6A14* escapes Xi at the BBB. The UCSC Genome Browser (https://genome.ucsc.edu/) shows no CpG island associated with *SLC6A14*, whereas most, but not all, genes subject to Xi have a CpG island. Genes subject to Xi typically have a methylated inactive allele and an unmethylated active allele as shown for *MECP2* in Fig. 1. In contrast, there are very few CpG sites in the promoter region for *SLC6A14*, and both copies of X are heavily methylated as is the X in males (Fig. 1). There was no difference between autism and control brain. Importantly, data from the Human Transcriptome Cell Atlas (https://www.humancellatlas.org/) indicates that *SLC6A14* is strongly expressed in fetal brain although it is not expressed in adult brain (Fig. S2). An important possibility is that *SLC6A14* expression at the BBB varies among individuals between 6–60 months of age.

**Fig. 1.**
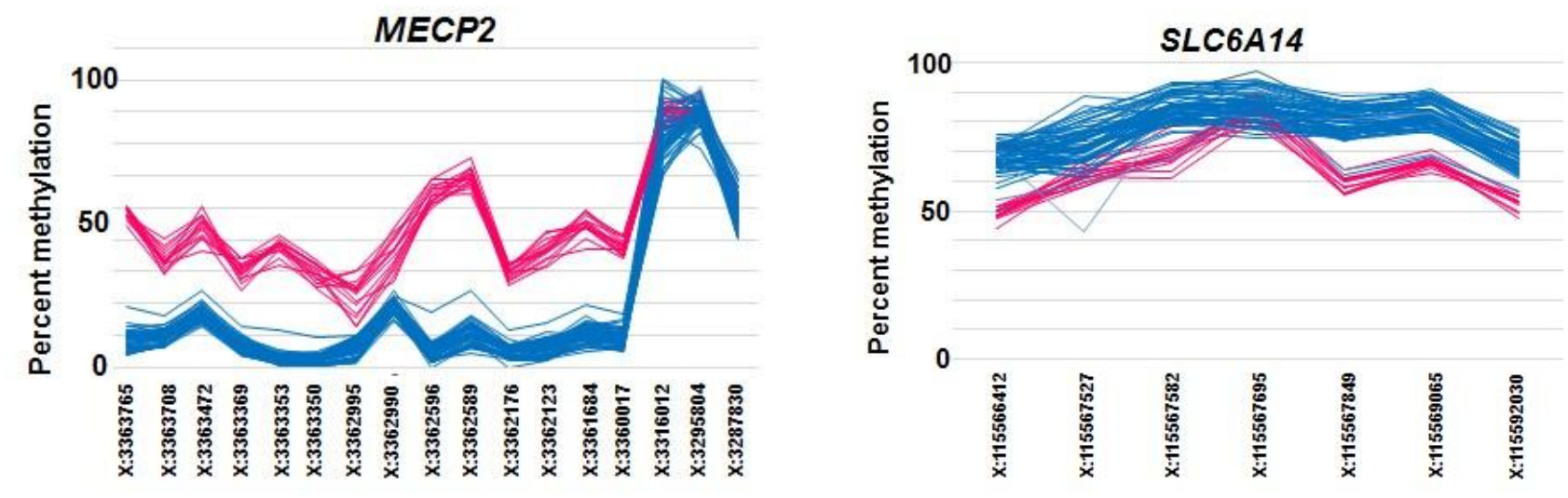
Differences in DNA methylation for *MECP2* and *SLC6A14* in human autism and control cerebellum. Blue = male; pink = female.

We evaluated transport of [^14^C]-carnitine across the BBB in living wild-type and *Slc6a14* null mice (-/-females and -/Y males), and Fig. 2A shows that in wild-type mice, cerebellar radioactivity was robustly higher in females than in males under four conditions, with 1.55x higher transport in females. Fig. 2B shows similar data comparing cerebellum with the rest of the brain. Although there are only three mice in each subgroup, there was no overlap between 24 male mice and 24 female mice in panels A-C of Fig. 2. The p values for each panel in Fig. 2 are provided in the figure legend and when combined by Stouffer’s method, they provide a p value of 5.9 x 10^-8^. The higher transport in females is consistent with *Slc6a14* escaping from Xi. As shown in Fig. 2C, *Slc6a14* null mice, which lack the ATB^0,+^ transporter, have 31% less carnitine transport in males and 62% less in females. This provides functional evidence in living mice that *Slc6a14* mediates substantial BBB transport and accounts for the sex difference in transport. This is the first evidence in living animals showing *Slc6a14*-dependent carnitine transport across the BBB. The residual transport in null mice may be mediated in part by OCTN2, encoded by autosomal *Slc22a5/SLC22A5* in rodents and human, which is well documented to transport carnitine across the BBB.^16^

**Fig. 2.**
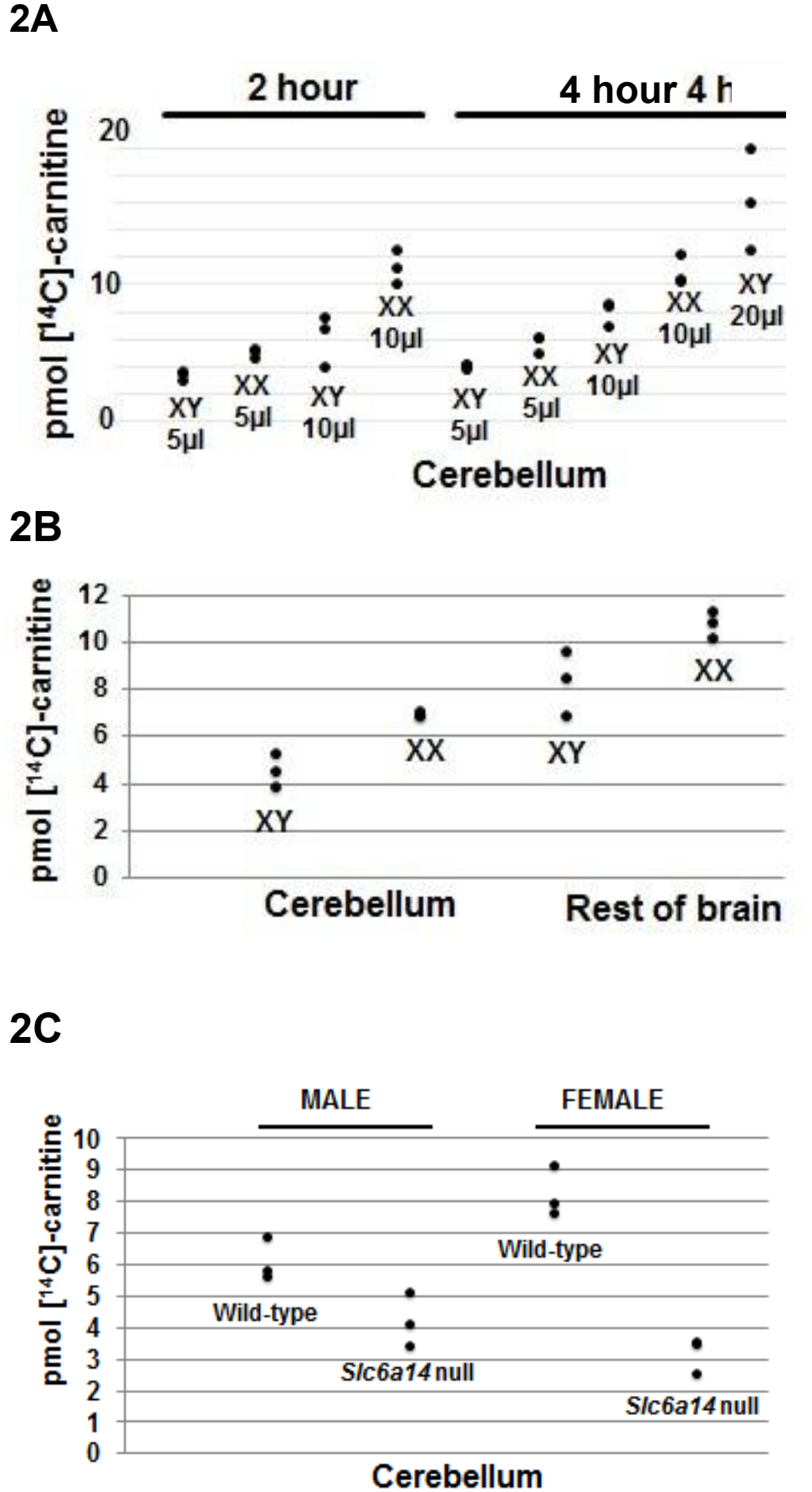
Increased uptake of [^14^C]-carnitine into female mouse brain compared to male brain and differences in [^14^C]-carnitine transport in *Slc6a14* null mice versus wild-type. Mice were injected as described in methods with the indicated µL of isotope (0.1µCi/µL) and sacrificed at the indicated times, and the specified brain regions were harvested. Panel 2A. Using two-way ANOVA for XX/XY, p = 0.00006. Panel 2B. Using two-way ANOVA for XX/XY, p = 0.002. Panel 2C. Using paired t-test for XX/XY, p = 0.002. Combining the three independent experiments by Stouffer’s method (Z = 5.42) gave p = 5.9 × 10^−8^.

## Discussion

The goal of this report is not to completely prove the BCD hypothesis, but to argue for the need for further studies to determine whether carnitine supplementation can reverse early symptoms or prevent autism. The escape of *Slc6a14* from Xi at the BBB in mice provides substantial but perhaps not conclusive evidence that escape from Xi for *SLC6A14* at the BBB could explain a major component of the FPE/MLE. Only studies in autism patients demonstrating that dietary modification can reverse early autism symptoms or reduce the risk of autism can address the full validity of the BCD hypothesis.

At the time the hypothesis was proposed in 2017, one obstacle was evidence that *SLC6A14* was not expressed in adult human brain. However, new information from the Human Transcriptome Cell Atlas (https://www.humancellatlas.org/) indicates that *SLC6A14* is abundantly expressed in human fetal brain, but not in adult brain (Fig. S2). For the BCD hypothesis, it is important that *SLC6A14* is expressed at the BBB in infancy, and expression in the fetus but not adult brain makes expression in infancy more probable, although there is no data on expression in infant (birth to 6 yr) brain to our knowledge.

The M:F sex ratio in autism is critical to discussions of any role for BCD hypothesis. The M:F ratio in essential autism varies widely among reports with some very high ratios, but overall, the M:F ratio of 6.5:1 suggested by Miles et al.^3^ is a reasonable median. They report that the essential autism group has higher sib recurrence, higher M:F ratio, higher IQ, fewer seizures, and more frequent regressive onset.^3^ There are reports of strikingly higher M:F ratios in essential autism. One example of a M:F ratio of 12.1:1 is shown in Fig. S3A in a series of individuals characterized as Asperger.^17^ An even more extreme M:F ratio of 23:1 (Fig. S3B) was found when autism patients were subdivided to separate those with both a normal physical examination (no syndromic or dysmorphic features) and a structurally normal brain by MRI.^2^ All reports of the M:F ratio in essential autism are very different from the near 1:1 ratio found in profound autism. One study^18^ stated that “children with profound autism were more likely to be female” based on the study of 20,135 8-year-old subjects with non-profound or profound autism studied in the US from 2000-2016; other reports of lower sex ratios in profound autism are similar.^18-20^

The important new information reported here is the results of the analysis of carnitine transport across the BBB in wild-type and *Slc6a14* null mice (-/- females and -/Y males). Studies in wild-type mice reveal 1.55-fold greater transport in female compared to male mice (n = 24 per sex; p < 5.9 × 10^−8^). These are the first studies of BBB transport in living animals. They indicate that *Slc6a14* is a major transporter of carnitine at the BBB, and the greater reduction in females compared to males provides strong, in vivo, functional evidence that *Slc6a14* escapes Xi at the mouse BBB. Assuming conservation across mouse and human and considering limited human data on escape from Xi (Fig. S1), it is likely that *SLC6A14* escapes Xi in the human BBB and thus explains a major component of the FPE/MLE in autism. The FPE/MLE is particularly strong in essential autism, although the effect of BCD could affect more complex phenotypes as discussed below.

There are extensive reports of low serum carnitine in autism dating from 1998.^21^ From the perspective of the BCD hypothesis, these associations are expected to be imperfect because many patients would have complex rather than essential autism and many samples would be collected before or after a transient period of carnitine deficiency (Fig.3). Despite these limitations, many studies report significant p values associating autism with low serum carnitine, especially two reports with a p value <0.001^22,23^ and another with p values <0.011 and <0.008.^24^ Whether these associations differ between essential and complex autism requires direct testing. BCD for most subjects is likely to be a transient nutritional risk as depicted in Fig. 3 occurring between the start of weaning until addition of meats to the diet. Illness limiting carnitine intake or absorption or a vegetarian diet could extend the risk interval. Whether transient carnitine deficiency causes neurological injury, and whether any effects are reversible, remains unknown. Assuming typical meat intake by 2-4 years of age, the risk period would end, unless other risk factors are present. There are reports that carnitine supplementation may provide benefits in autism, but the general opinion is that these studies are not conclusive. A systematic review rated the strength of evidence for carnitine as insufficient.^25^ One case report describes a male with *TMLHE* deficiency and two episodes of regression who appeared to benefit from carnitine supplementation.^26^

**Fig. 3.**
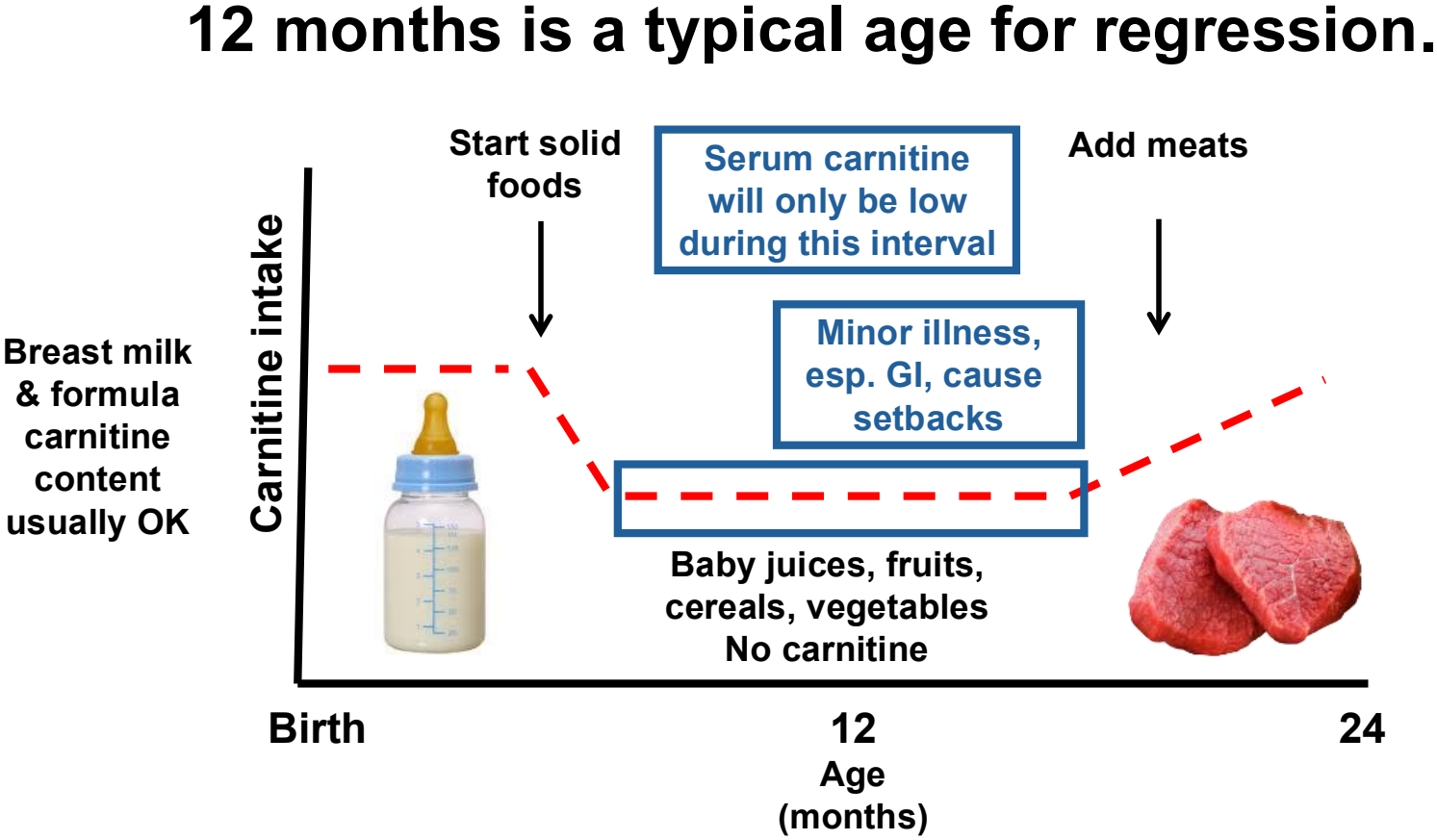
A model for transient carnitine deficiency in infancy.

Although biosynthesis of carnitine occurs in humans, there is no evidence that this synthesis is sufficient for normal brain development in infants and children. Numerous national and global authorities and health agencies state that carnitine is not an essential nutrient because humans can synthesize it, but there is no evidence that this synthesis is adequate at all ages, with all diets, and in all tissues; this topic was discussed extensively in the 2017 BCD hypothesis report.^1^ Recent statements have followed the conclusion that carnitine is not an essential nutrient. In1992, Rebouché^27^ deviated from the mainstream stating that “Segments of the human population suggested as having a requirement for carnitine include infants (premature and full-term), patients on long-term parenteral nutrition, and perhaps children.” The adequacy of endogenous carnitine synthesis developmental or nutritional contexts warrants further study, and Rebouché may prove to be accurate in stating that carnitine is essential in a subset of healthy infants and children.

Does the infant brain depend more on endogenous synthesis of carnitine or transport across the BBB to meet its needs? The low penetrance (<10%) for autism in *TMLHE* deficient males, suggests that endogenous synthesis is not necessarily the major source of carnitine in the brain and that usual dietary carnitine combined with transport mechanisms is sufficient for normal health and development in most circumstances, including at least 90% of *TMLHE* deficient males who cannot synthesize carnitine. The mouse data reported here is consistent with the BCD hypothesis and suggests that transport across the BBB by *SLC6A14* could be at least as important as synthesis for the brain in some circumstances.

It is generally accepted that breast milk and milk-based commercial infant formulas contain substantial carnitine that is sufficient for normal brain development if they are the sole source of caloric intake. Breast milk contains 0.8–1.5 mg/100 kcal and Enfamil^®^ and Similac^®^ contain 1.5-2 mg/100 kcal. Carnitine intake upon weaning is far more complex (Fig. 3). To the extent that juices, fruits, cereals, and vegetables - all containing negligible carnitine - are introduced in the absence of meats, there is an interval of low carnitine intake until meats are added. This assumes that calories and carnitine from milk are reduced as solid foods are introduced. For comparison, Beech-Nut Beef & Beef Broth contains 65-70 mg carnitine per 100 kcal. The first recognition of autism symptoms or regression often occurs in the 12-24-month age interval^28^ which is compatible with Fig. 3. Minor illnesses including refusal of oral intake, use of electrolyte solution feeding, fever, vomiting, or diarrhea may contribute to whole body carnitine depletion, and this could lead to the onset or worsening of autism symptoms. There is evidence of greater prevalence of GI symptoms among children with ASD.^29,30^ GI symptoms are often viewed as part of the autism phenotype, but it is possible that various episodes of GI illness may be a trigger for BCD. The risk of BCD would be expected to involve primarily infants with essential autism and normal brain imaging and not infants with more complex autism or profound autism.

Initially, the BCD hypothesis was envisioned in individuals not having other autism-related mutations. In discussions, S. Scherer (Toronto) suggested that BCD could have effects across the autism spectrum of severity as depicted in Fig. 4. For example, the 16p11.2 deletions and duplications are relatively frequent and widely studied and are examples of intermediate autism severity.^31^ There is some evidence that these phenotypes are more severe in males, and one group^32^ concluded “Being female sex was a protective factor for both deletion and duplication carriers.” BCD could play a role in a subset of such 16p11.2 del/dup patients (Fig. 4). Any BCD effects on patients with profound autism would likely be minimal.

**Fig. 4.**
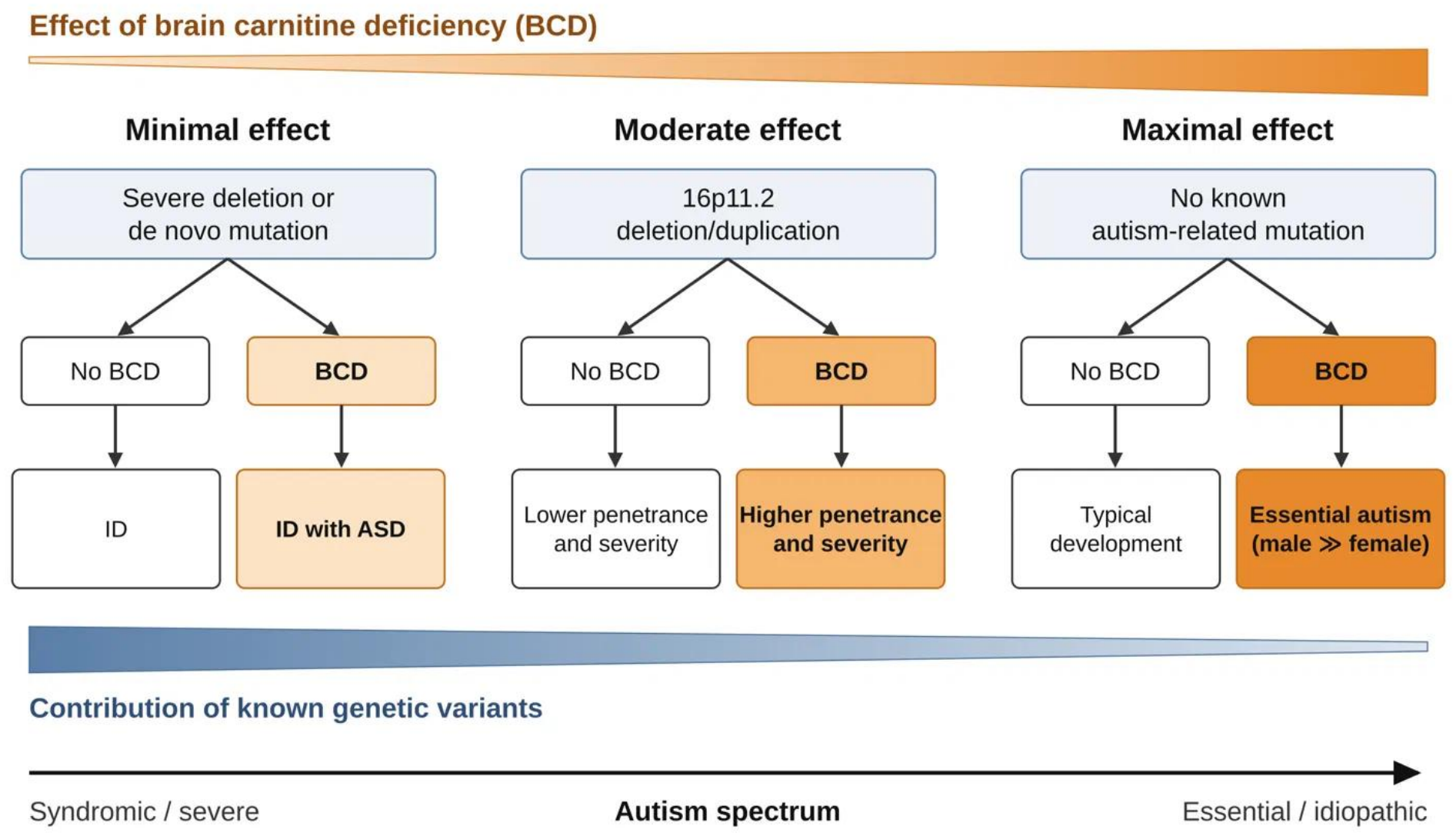
A model for varying role of BCD according to patient genotype. ASD, autism spectrum disorder; BCD, brain carnitine deficiency; ID, intellectual disability.

The source of the FPE/MLE is a longstanding debate in autism. Most discussions of FPE hypothesize a linear threshold model (LTM). Recent suggestions that the inactive X chromosome mediates the FPE also assume an LTM model.^8,33^ Although many authors posit an LTM, one in-depth report concluded “that several key predictions of the differing thresholds LTM are not supported by current data.”^34^ Instead, we propose a two-component etiology, first an autism susceptibility genotype including a possibly normal XX or XY genotype and second a BCD effect based partially on additional genotype such as *TMLHE* deficiency but primarily based on diet and illnesses that affect carnitine intake and absorption (Fig. 4). A significant faction of essential autism may be a preventable, nutritional deficiency disorder.

One limitation of this study is the extensive discussion of the possibility that some fraction of autism, especially essential autism, could be prevented by carnitine supplementation of infant diets, but no studies of autism patients are presented. It is argued that escape from Xi for *SLC6A14* at the human BBB likely explains a major component of the FPE/MLE in autism, but this depends heavily on the assumption that Xi for *Slc6a14/SLC6A14* is conserved between mouse and human. It is reported that *TMLHE* deficient male and female mice do not develop abnormalities often found in mouse models of autism.^11^ However, mouse models demonstrating these behaviors typically have genotypes that cause complex autism and often have brain malformations, neither of which are present in essential autism.

## Acknowledgments

We thank An Ye for technical contributions. We thank Robert S Nussbaum, James R. Lupski and Pawel T Stankiewicz for critical reading, but the opinions and conclusions are the responsibility of the authors.

## Web Resources

UCSC Genome Browser http://genome.ucsc.edu/

International Mouse Phenotyping Consortium (IMPC, http://www.mousephenotype.org/)

GTEx Portal https://gtexportal.org

Human Transcriptome Cell Atlas https://www.humancellatlas.org/

---

**Fig. S1.**
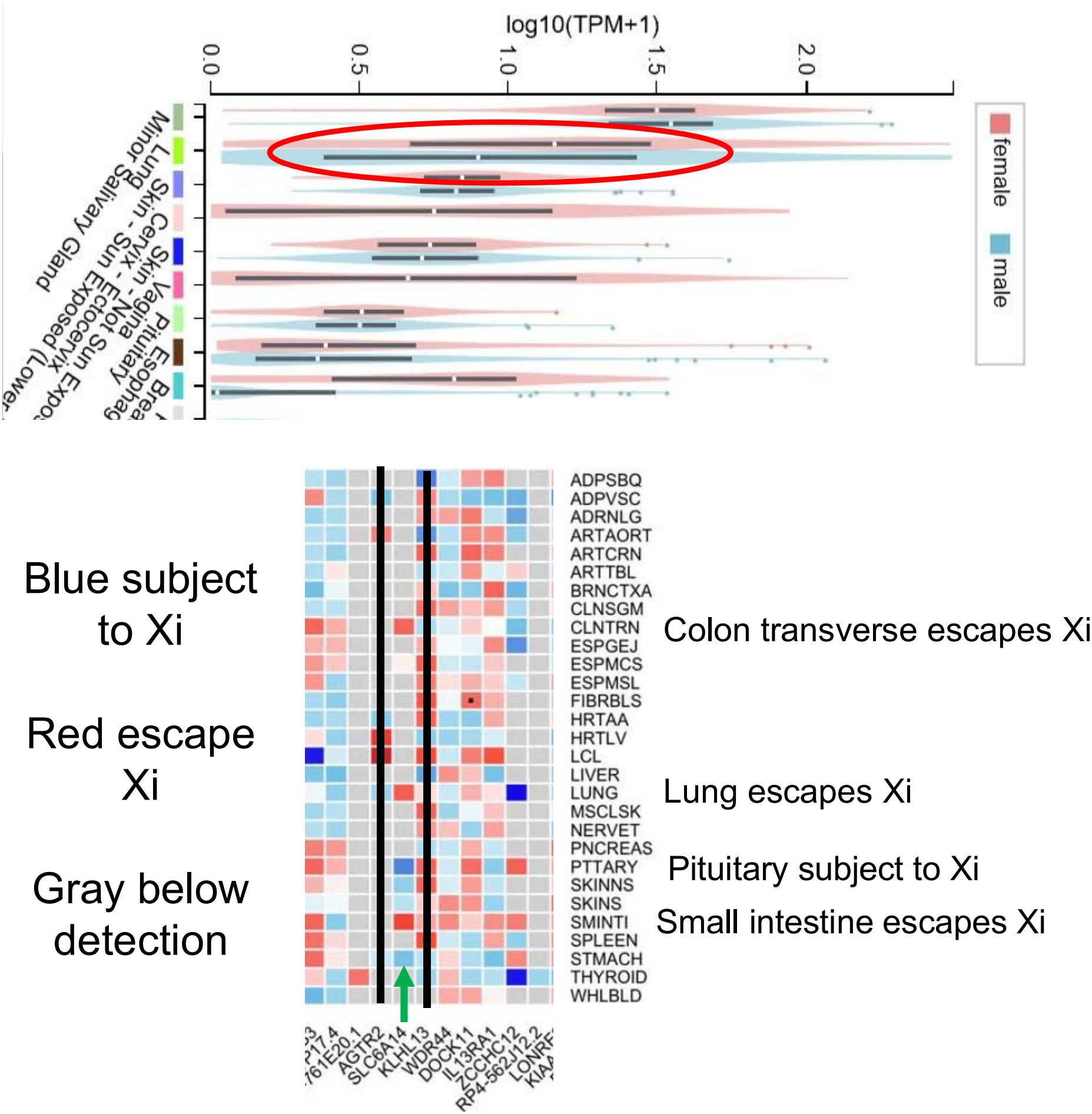
Evidence for SLC6A14 escape from X-inactivation. **A**. GTEx Data indicate escape from X-inactivation in human lung. GTEx Portal (https://www.gtexportal.org/home/gene/SLC6A14#geneExpression). **B**. Modified from Tukiainen et al.^15^.

**Fig. S2.**
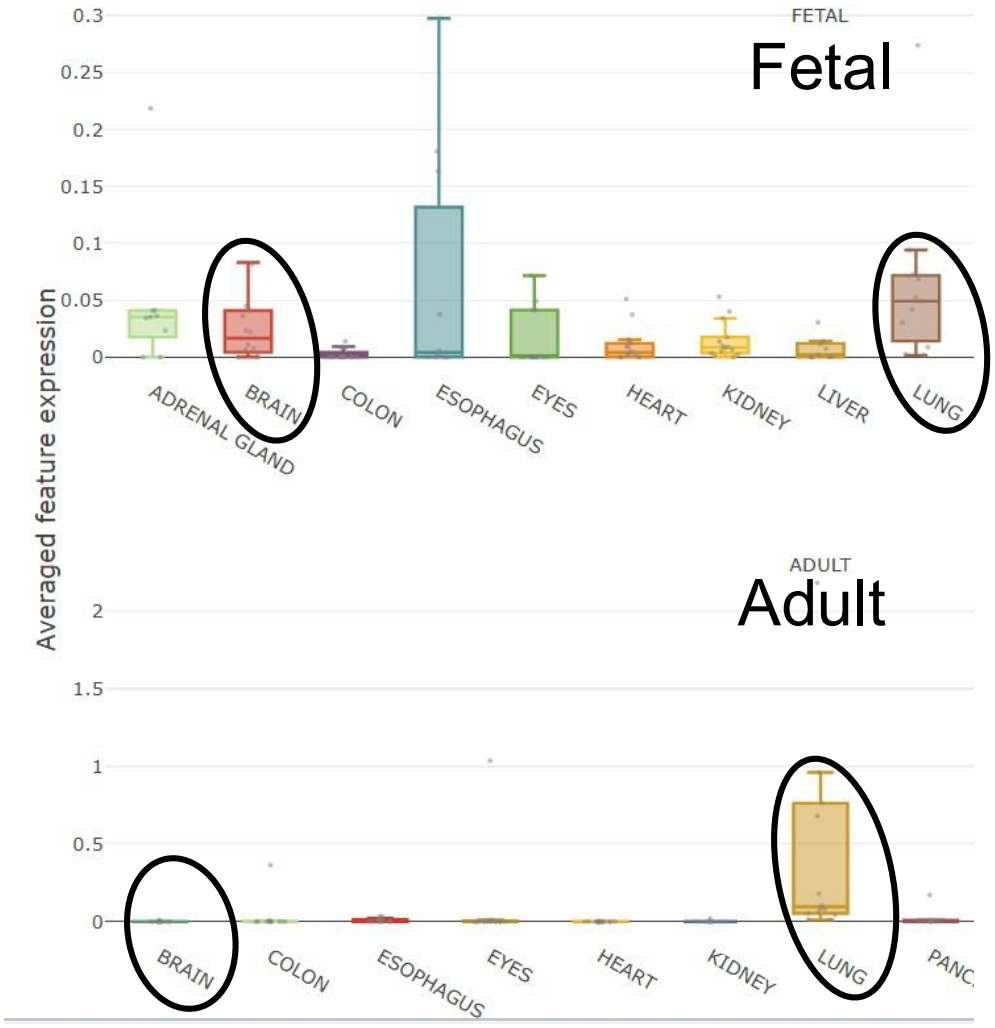
From the Human Transcriptome Cell Atlas (https://www.humancellatlas.org/)

**Fig. S3.**
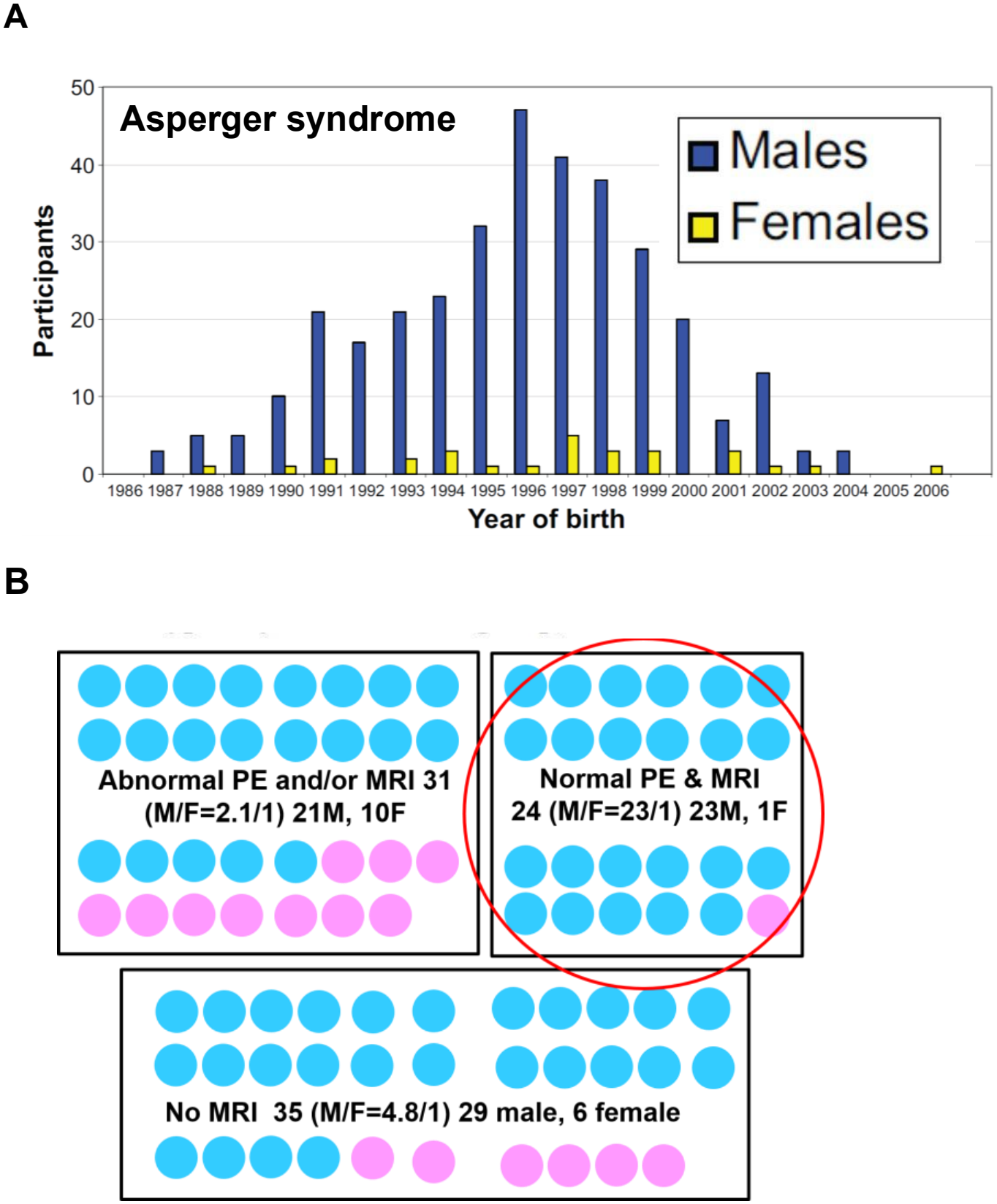
Examples of extreme male:female ratios in essential autism. **A. Male:female ratios for Asperger syndrome**. Modified from Whiteley et al.^17^ with permission. **B. Male:female ratio for a subset of essential autism**. Modified from Miles and Hillman.^2^ **A**

